# DRAM2: scalable software for annotation and interpretation of microbial metabolism across ecosystems

**DOI:** 10.64898/2026.12.15.774208

**Authors:** Mikayla A. Borton, Kaela K. Amundson, Madeline Scyphers, Jared B. Ellenbogen, Ikaia Leleiwi, Christopher E. Chorpenning, Emily Aguiler-Pine, Ayda Lewis, Molly Chen, Abigail A. Glick, Laura Mason, Emily Hyde, Bridget B. McGivern, Michael A.P. Vega, Laura K. Moore, Sophie K. Jurgensen, Emily K. Bechtold, Alexandra M. Wettengel, Annika Mosier, Clara Chan, Lisa Y. Stein, Christopher S. Miller, Laura A. Hug, Brett J. Baker, Kelly C. Wrighton

**Affiliations:** Department of Food Science and Human Nutrition, Colorado State University, Fort Collins, CO, USA; Department of Soil and Crop Sciences, Colorado State University, Fort Collins, CO, USA; AgNext, Department of Animal Sciences, Colorado State University, Fort Collins, CO, USA; Department of Integrative Biology, University of Texas at Austin, Austin, TX USA; Cell and Molecular Biology Program, Colorado State University, Fort Collins, CO, USA; Department of Biology, University of Waterloo, Waterloo, ON, Canada; Department of Marine Science, University of Texas at Austin, Port Aransas, TX, USA; Department of Chemistry and Biochemistry, University of Wisconsin–Eau Claire, Eau Claire, WI, USA; School of Civil and Environmental Engineering, Cornell University, Ithaca, NY, USA; Department of Integrative Biology, University of Colorado Denver, Denver, CO, USA; Department of Earth Sciences, University of Delaware, Newark, DE, USA; Department of Biological Sciences, University of Alberta, Edmonton, AB, Canada

**Keywords:** genome-resolved, function, metagenomics, metatranscriptomics, traits, bioinformatics, microbial ecology, Nextflow, microbiome, multi-omics

## Abstract

The rapid expansion of microbial genomic resources has outpaced the ability to translate them into biological insight, limiting progress toward predictive microbiome science. Addressing this challenge requires not only scalable annotation but also improved functional resolution, standardized metabolic inference, and interpretation within ecological contexts. Here, we introduce DRAM2, a re-engineered platform that brings these capabilities together. To make metabolic interpretation tractable at scale, a modular computational architecture accelerates annotation up to ninefold, supports incremental analyses, and enables users to tailor computational expenditure to biological objectives. Beyond computational scalability, expanded annotation resources, including 45 newly developed and validated protein models, improve functional specificity, while expert curation nearly doubles the number of curated metabolic gene entries. Building on this expanded metabolic knowledge, DRAM2 integrates evidence from diagnostic genes, supporting pathways, and alternative enzyme systems to infer 28 genome-resolved metabolic traits, with performance evaluated against physiologically characterized microorganisms. To contextualize these metabolic capabilities, five ecosystem-specific summaries prioritize and resolve functions relevant to biogeochemical, agricultural, aquatic, engineered, and gut systems, making specialized metabolic knowledge accessible. By incorporating gene abundance and expression data, DRAM2 further extends metabolic interpretation from individual genomes to quantitative functional profiles of microbial communities. DRAM2 thus transforms genomic inventories into reusable metabolic knowledge, laying the foundation for cross-study synthesis, mechanistic modeling, and AI-assisted discovery in predictive microbiome science.

---

Advances in metagenomics have generated vast collections of microbial genomes and even larger gene inventories^1–3^, yet translating these genomic resources into biological insight remains a barrier to predicting microbiome function. The original Distilled and Refined Annotation of Metabolism (DRAM1) helped bridge this gap by unifying annotations across databases to interpret microbial carbon and energy metabolism^4^. Among established tools for inferring microbial metabolism from genomic data^5,6^, DRAM1 has achieved widespread adoption, with 1,407 cumulative citations to date and 50,000 downloads over a recent six-month period. Here, we introduce DRAM2, a re-engineered annotation platform that combines scalable computation, improved annotation specificity, quantitative multi-omic integration, genome-resolved metabolic inference, and ecosystem-informed functional interpretation.

DRAM2 retains the three-stage workflow of DRAM1, progressively transforming gene-level annotations (ANNOTATE) into curated metabolic summaries (SUMMARIZE) and interactive visualizations (VISUALIZE) (**Fig. 1A, Fig. S1**). A major advance is the integration of quantitative metagenomic and metatranscriptomic data, extending beyond DRAM1’s presence or absence interpretation. By linking user-provided gene abundance or expression measurements to gene identifiers, DRAM2 enables aggregation and visualization of quantitative functional profiles across microbial communities (**Fig. S2**). Thus, DRAM2 connects gene-level annotations to community-level functional abundance and expression within a single framework.

**Figure 1.**
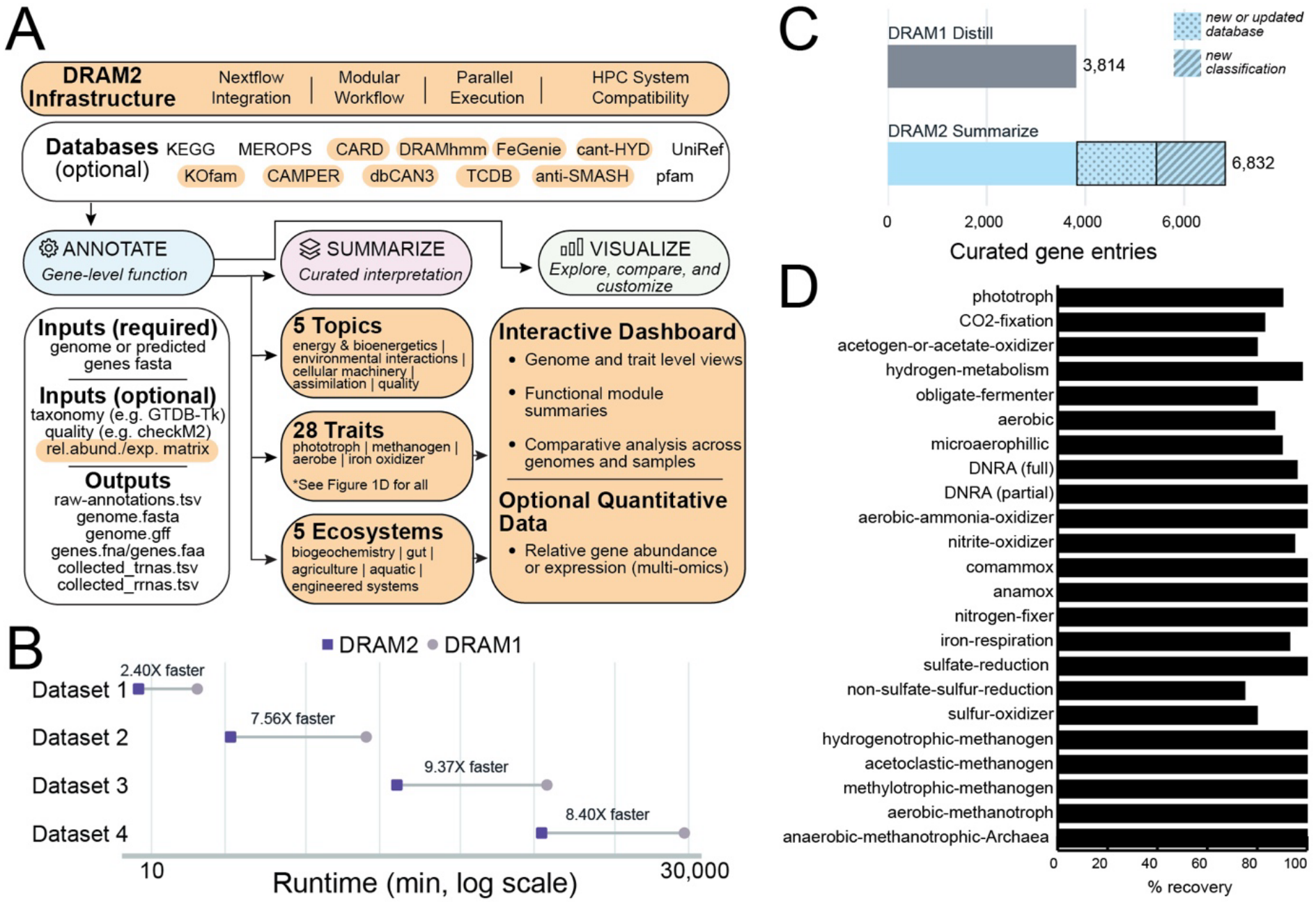
DRAM2 workflow, runtime benchmarks, expanded functional summaries, and metabolic trait recall. Orange highlighting denotes features and resources that are new or revised in DRAM2. (A) DRAM2 uses a modular Nextflow workflow with parallel execution and HPC compatibility. ANNOTATE searches selected reference databases to assign gene-level functions from genome or predicted-gene FASTA files. SUMMARIZE organizes annotations into five functional topics, 28 metabolic traits, and five ecosystem-specific summaries. VISUALIZE provides an interactive dashboard for comparing genomes and samples and can incorporate relative gene abundance or expression data. (B) Runtimes for matched KOfam-only runs of DRAM1 and DRAM2 using equivalent hardware and threads, shown in minutes. The datasets scale in genome and gene size (Dataset 1-4) from 1, 15, 208, and 2,506 genomes containing 4,249, 53,980, 855,762 and 6,757,367 genes respectively. Speedups, calculated as DRAM1 runtime divided by DRAM2 runtime, were 2.4x, 7.6x, 9.4x, 8.4x respectively. (C) DRAM1 Distill (v1.4.4) contained 3,814 curated gene entries and DRAM2 Summarize contains 6,832. Of the additional entries, 53% reflect new or updated databases (dotted) and 47% come from new classifications (striped). (D) Recall for each ‘Trait’ is shown, calculated as the percentage of reference genomes positive for that trait (via manual curation) that DRAM2 correctly identified as positive.

DRAM2 simplifies installation through packaged software and preformatted databases, reducing installation time by 1.7-fold and peak RAM requirements by 42-fold (**Supplementary Data 1, Supplementary Note 1**). DRAM2 replaces DRAM1’s monolithic pipeline with a modular, Nextflow-based architecture, enabling incremental annotation and updated metabolic summaries without repeating database searches (**Fig. 1A**). Code re-engineering and parallelized execution accelerated annotation by 2.4-fold for a single genome and 7.6- to 9.4-fold for larger, real-world datasets under the tested HPC configuration (**Fig. 1B, Supplementary Data 1**). Benchmarking across four genomic datasets (1–2,506 genomes) and six increasingly comprehensive database configurations demonstrated that expanding from KOfam-only (DB1) to 12 databases (DB6) increased runtimes by 2.2- to 6.2-fold, depending on dataset size (**Fig. S3AB, Supplementary Note1**), underscoring the computational value of tailoring annotation scope to biological questions. Distributed execution also reduced peak per-job memory demands for larger datasets (**Fig. S3C**). This scalable architecture supports automated input partitioning, multithreading, CPU- and GPU-based computing, and HPC workload managers such as Slurm.

In DRAM2, expansion from 5 to 13 annotation databases improved coverage of transporters^6,7^, specialized organic compounds^8,9^, iron cycling^10^, antibiotic resistance^11^, and secondary metabolism^12^ (**Fig. 1A**). To address metabolic blind spots in conventional annotation, we developed DRAMhmm, a database of 78 curated Hidden Markov Models (HMMs), with 45 newly developed and validated for DRAM2 (**Supplementary Data 1**). For example, 14 customized HMMs (from 1,176 sequences) now distinguish ammonia and particulate methane monooxygenases, supporting differentiation of aerobic nitrifiers from methanotrophs (**Supplementary Note 2**).

SUMMARIZE, the second stage, organizes annotations into three levels: five ‘Topics’ (functional gene modules), 28 ‘Traits’ (genome-resolved energetic lifestyles), and five ‘Ecosystems’ (environment-associated genes and traits) (**Fig. 1A**). DRAM2 nearly doubles curated gene entries from 3,814 to 6,832, with additions arising from new curation of existing annotations (47%; e.g., bile salt metabolism) and new or updated databases (53%; e.g., DRAMhmm, dbCAN3^13^) (**Fig. 1C**). Exemplifying this expanded curation, the new environmental interaction and adaptation ‘Topic’ comprises 805 gene entries across six modules, including expanded coverage of osmoprotection and metal resistance. The functional organization and content of ‘Topics’ are detailed in **Fig. S4** and **Supplementary Note 3**. Each annotation is represented only once across ‘Topics’, preventing double counting when aggregating functional annotations, gene abundance, or expression data.

VISUALIZE, the third stage, provides an interactive dashboard for comparing functional content across genomes or samples (**Fig. 1A**). A major advance in DRAM2 is ‘Traits’, which integrates diagnostic genes, supporting pathway genes, and alternative enzyme systems (e.g., particulate or soluble methane monooxygenase) to infer 28 genome-level metabolic capabilities. Taxonomic information further refines inferences where gene homology alone is insufficient, such as resolving substrate-specific methanogenic pathways. Two confidence tiers distinguish higher-confidence trait assignments from less resolved metabolic predictions (**Supplementary Note 4, Supplementary Data 1**). ‘Traits’ are reported as tabular outputs in SUMMARIZE and displayed in dedicated trait and ecosystem heatmaps in VISUALIZE.

Validation against physiologically characterized microorganisms demonstrated ≥85% recall for 18 of the evaluated traits (**Fig. 1D**). Recall was highest for nitrogen cycling, methane metabolism, and sulfate reduction, but lower for iron cycling. Given their reliance on gene suites, we recommend applying ‘Traits’ to genomes with >70% completeness and <10% contamination^14^. Targeted annotation using only KOfam and DRAMhmm reduces runtimes threefold (DB2; **Fig. S3**), enabling rapid metabolic screening of thousands of genomes and prioritization of genomes for comprehensive annotation.

To facilitate metabolic interpretation without requiring extensive expertise in microbial metabolism, DRAM2 introduces five curated ‘Ecosystem’ outputs (biogeochemical, agricultural, aquatic, engineered, and gut). Each encompasses 99 to 134 functional features and incorporates 5 to 19 metabolic ‘Traits’, reflecting the ecological relevance of these functions (**Fig. 2**). Each ‘Ecosystem’ retains a shared metabolic framework while tailoring functional resolution to environmental context. For example, agricultural outputs emphasize genes for plant biomass degradation and plant growth regulators, gut outputs resolve host-associated glycans and drug metabolism, and aquatic outputs provide greater resolution of algal polysaccharides and phototrophic strategies (**Fig. 2**).

**Figure 2.**
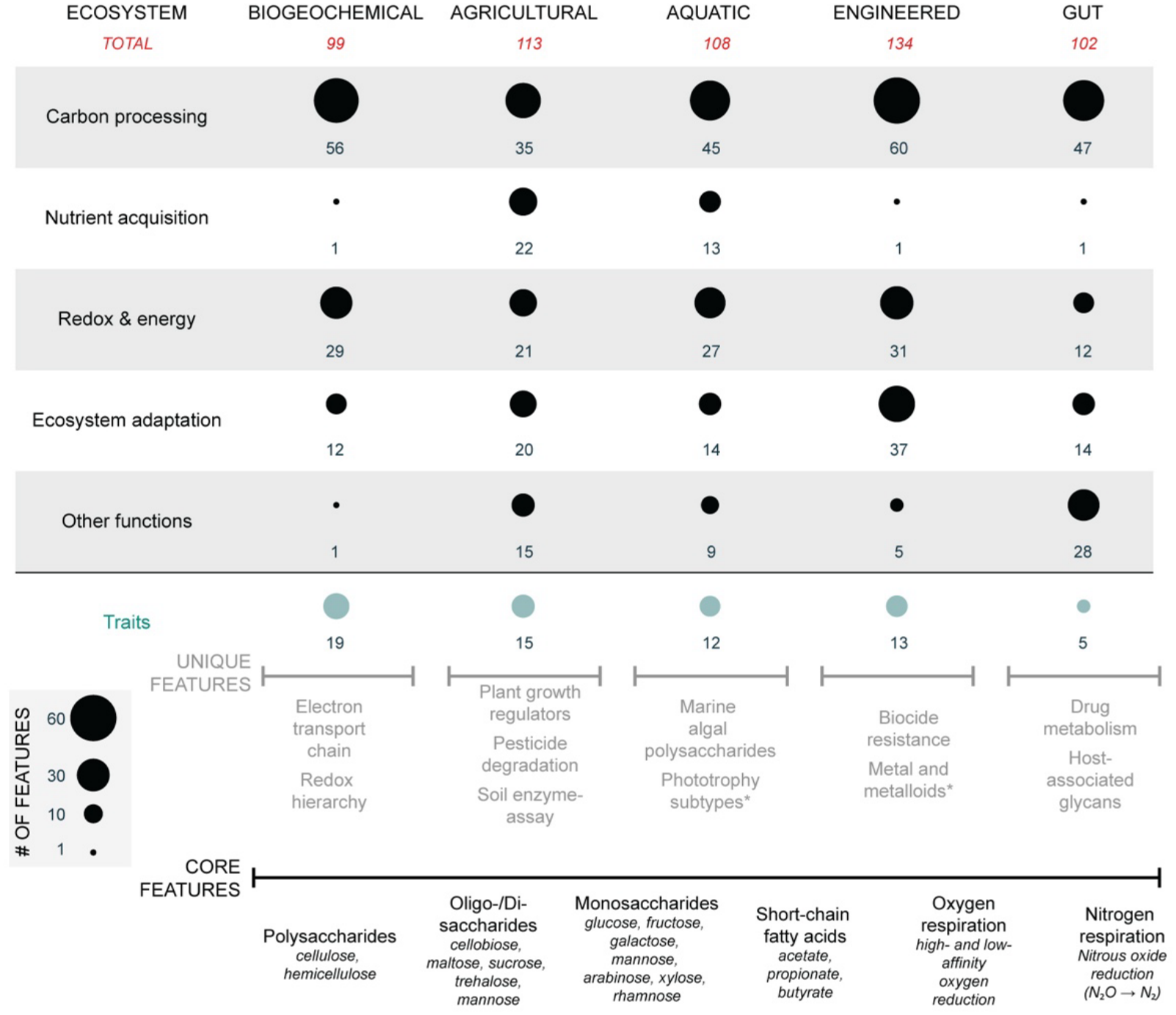
Functional breadth and ecosystem-specific resolution of DRAM2. Bubble plot showing the distribution of curated functional features across five DRAM2 ‘Ecosystems’: biogeochemical, agricultural, aquatic, engineered, and gut. Circle size represents the number of features in each functional category, with exact counts shown below the circles and ecosystem totals above the columns. Carbon processing represents the largest functional category across all five ecosystems, whereas nutrient acquisition, redox and energy metabolism, ecosystem adaptation, and other specialized functions receive different emphasis depending on ecological context. Teal circles indicate the number of metabolic ‘Traits’ represented in each ‘Ecosystem’. The lower panels distinguish unique features prioritized within an individual ‘Ecosystem’ from core features shared across all the ‘Ecosystems’. Among the unique features, asterisks denote metabolic functions represented across multiple ecosystems but curated at greater resolution within the indicated ecosystem.

Beyond facilitating biological interpretation, ‘Ecosystem’ selection guides database choice, allowing users to prioritize ecologically relevant annotation resources rather than defaulting to all databases, which increases computational expenditure without necessarily improving biological insight. ‘Ecosystem’ interpretations build upon the underlying ANNOTATE and SUMMARIZE outputs, allowing users to incorporate additional annotations or generate new ‘Ecosystem’ outputs as research objectives evolve. Importantly, ‘Ecosystem’, ‘Trait’, and VISUALIZE rules share a common syntax, enabling users to extend existing curation, develop new rules, and generate customized outputs.

As microbial genomic datasets continue to expand^1,2,15,16^ ,translating genomic information into predictive understanding of microbiome function remains a central challenge. DRAM2 combines scalable computation with expert-curated metabolic knowledge, providing human-interpretable visualizations and machine-readable outputs that retain standardized annotation identifiers^13,17^. Like other Genome Consortium Standards^18^, DRAM2 provides a standardized annotation framework and associated metabolic ruleset that supports FAIR data principles and readily enables functional synthesis across studies. This community-extensible framework supports biological discovery while providing a foundation for genome-informed mechanistic modeling^19,20^ and emerging AI-assisted approaches to metabolic interpretation, advancing the capacity to predict microbial function across biological scales.

## Data Availability

DRAM2 source code is available on GitHub (https://github.com/BortonWrightonLabs/DRAM).

## Acknowledgments

We thank Rory Flynn, Michael Shaffer, and Reed Woyda for their contributions to the earlier development of DRAM, and Rich Wolfe and Tyson Claffey for managing the servers that supported this work.

## Author contributions (CRediT roles)

Conceptualization: M.A.B., K.C.W.

Funding acquisition: M.A.B., K.C.W., C.S.M

Software: M.A.B., M.S., B.M., C.S.M., K.C.W.

Methodology: K.K.A., M.S., J.B.E., C.C., E.A.-P., A.L., M.C., L.Ma., A.G., L.Mo., S.J., B.M., E.B., A.W., A.M., Cl.C., L.S., C.S.M., L.H., B.B.

Validation: K.K.A., M.S., J.B.E., C.C., E.A.-P., E.H., L.Ma., L.Mo., S.J., M.V., E.B., A.W.

Resources: M.A.B., K.K.A., J.B.E., C.C., S.J., E.B., K.C.W.

Data curation: M.A.B., K.K.A., J.B.E., I.L., C.C., M.C., L.Ma., L.Mo., E.B.

Visualization: M.A.B., K.K.A., K.C.W.

Writing – original draft: M.A.B., K.K.A., I.L., K.C.W.

Writing – review & editing: All authors.

## Supplementary Figures

**Figure S1.**
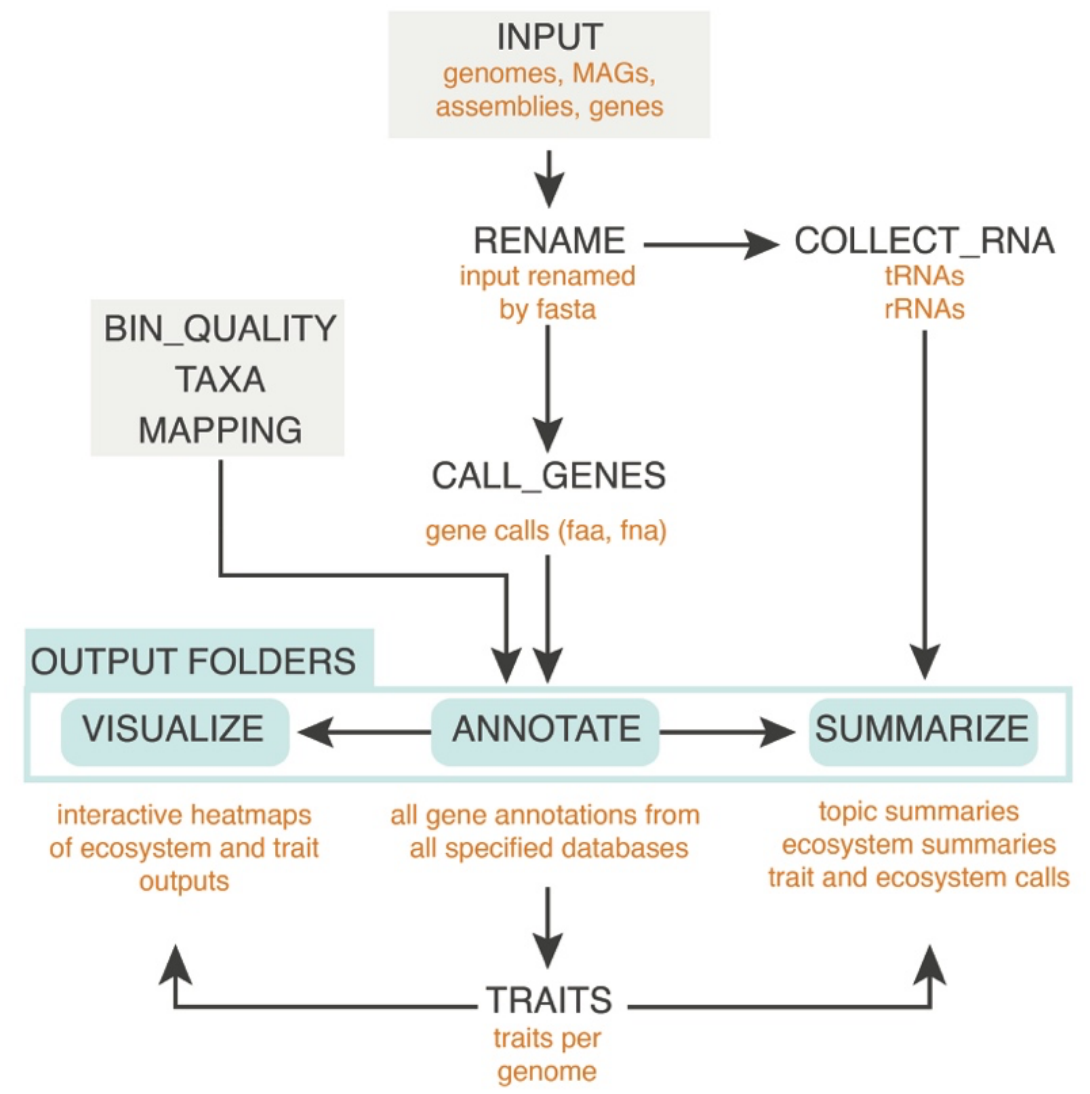
DRAM2 workflow for functional annotation and metabolic interpretation. DRAM2 accepts genomes, metagenome-assembled genomes (MAGs), assemblies, or previously called genes. For assembly inputs, DRAM2 can rename FASTA sequence identifiers, predict protein-coding genes, and identify transfer RNAs (tRNAs) and ribosomal RNAs (rRNAs). ANNOTATE compiles gene-level hits from user-selected reference databases. TRAITS applies curated rules to infer genome-level metabolic traits, SUMMARIZE organizes annotations into functional topics and ecosystem-specific categories, and VISUALIZE generates interactive heatmaps of ecosystem functions and metabolic traits. Users can also input bin-quality estimates, taxonomic assignments, and per-sample gene/genome abundance or expression values derived from read mapping (MAPPING). Arrows indicate data flow, and blue boxes denote output folders.

**Figure S2.**
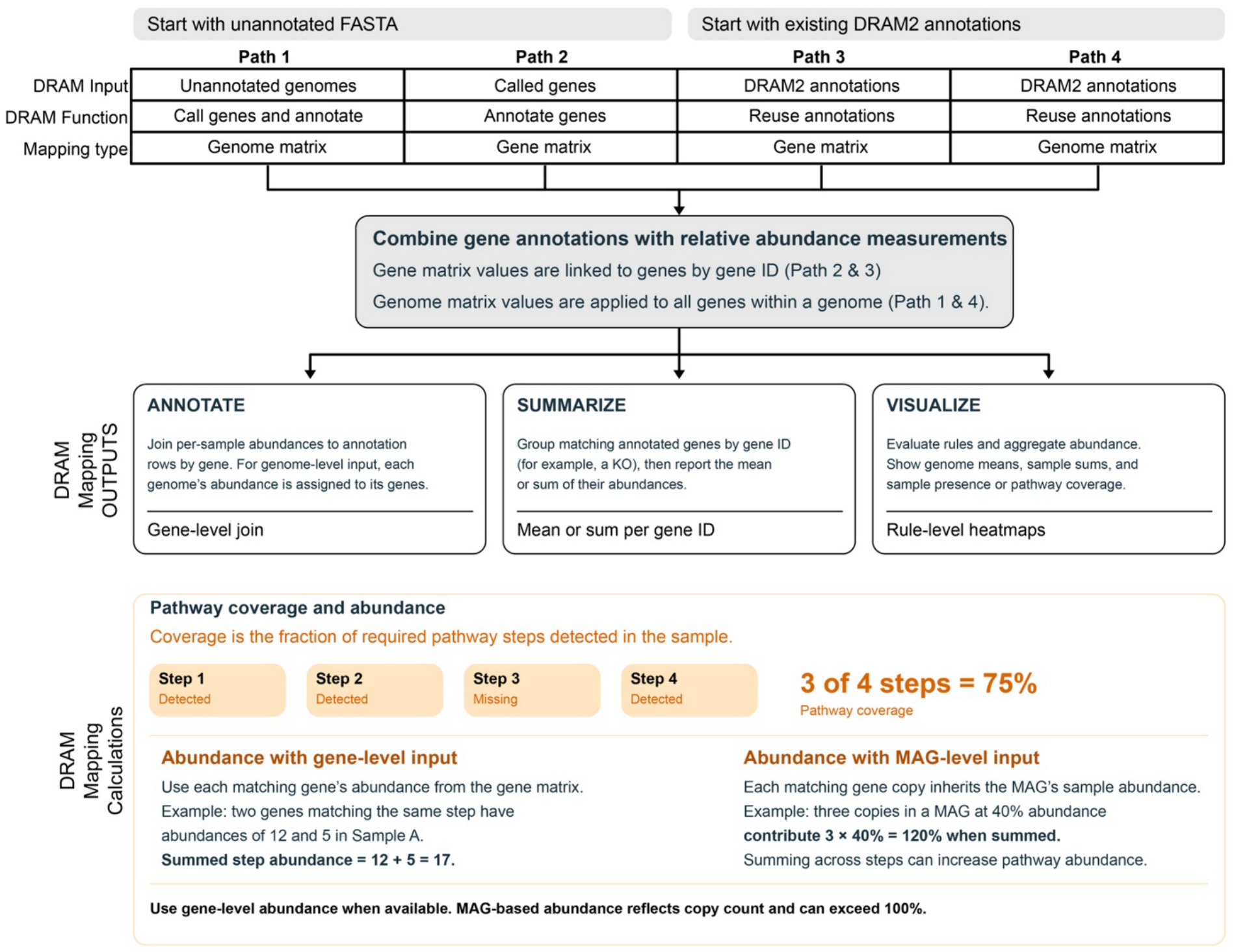
Integration of gene and genome abundance into DRAM2 outputs. DRAM2 accepts user provided mapping files that link relative abundance measurements (genes, transcripts) to gene identifiers. ANNOTATE joins abundance values to annotation rows by unique gene identifier. When relative abundance is provided at the genome level, each genome’s per-sample abundance is assigned to its annotated genes. SUMMARIZE reports the mean or sum of abundances for genes sharing a database identifier, such as a KEGG Ortholog (KO). VISUALIZE applies functional rules to generate heatmaps of sample-level abundance sums, genome-level means across samples, and sample-level presence or pathway coverage. For sample-level coverage, different metagenome-assembled genomes (MAGs) can contribute different steps of the same pathway. The example shows how detecting three of four steps yields 75% coverage and how that fraction scales abundance for a completion-weighted rule.

**Figure S3.**
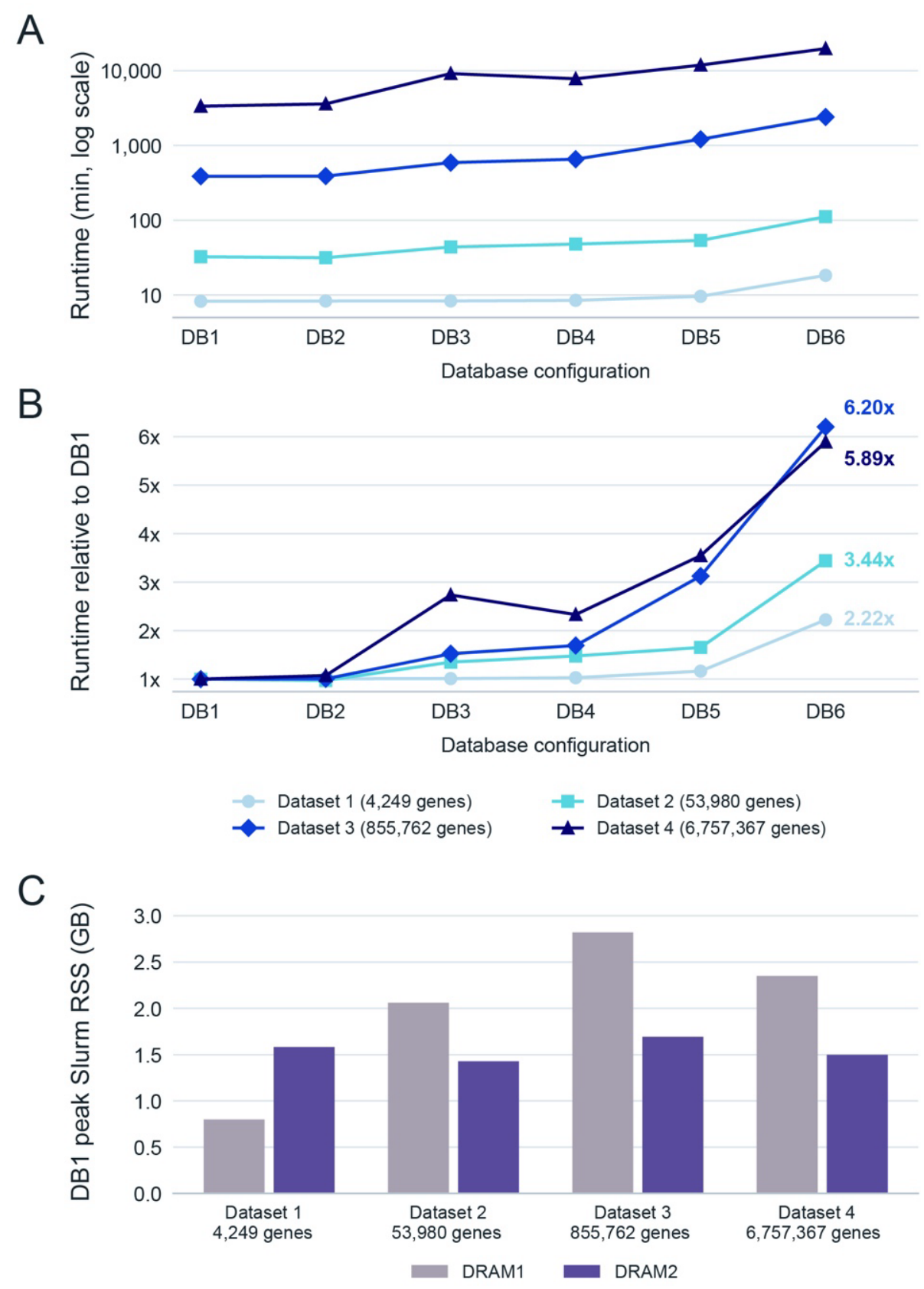
DRAM2 computational performance across dataset sizes and database configurations. (A) DRAM2 wall-clock annotation runtime (minutes, log scale) across four datasets containing 1, 15, 208, and 2,506 microbial genomes (4,249, 53,980, 855,762, and 6,757,367 genes, respectively) and six database configurations of increasing scope (DB1–DB6; defined in Supplementary Note 1). (B) Relative DRAM2 annotation runtime, calculated by dividing the elapsed runtime for each database configuration by the DB1 (KOfam-only) runtime for the same dataset. (C) Maximum per-job peak resident set size (RSS, GiB) for matched DRAM1 and DRAM2 runs using KOfam alone (DB1). DRAM1 executes as a single Slurm job, whereas DRAM2 distributes computation across multiple jobs, with the highest individual job peak RSS reported. Benchmarks were conducted under a defined HPC configuration and were not optimized for maximum computational throughput (**Supplementary Note 1**).

**Figure S4.**
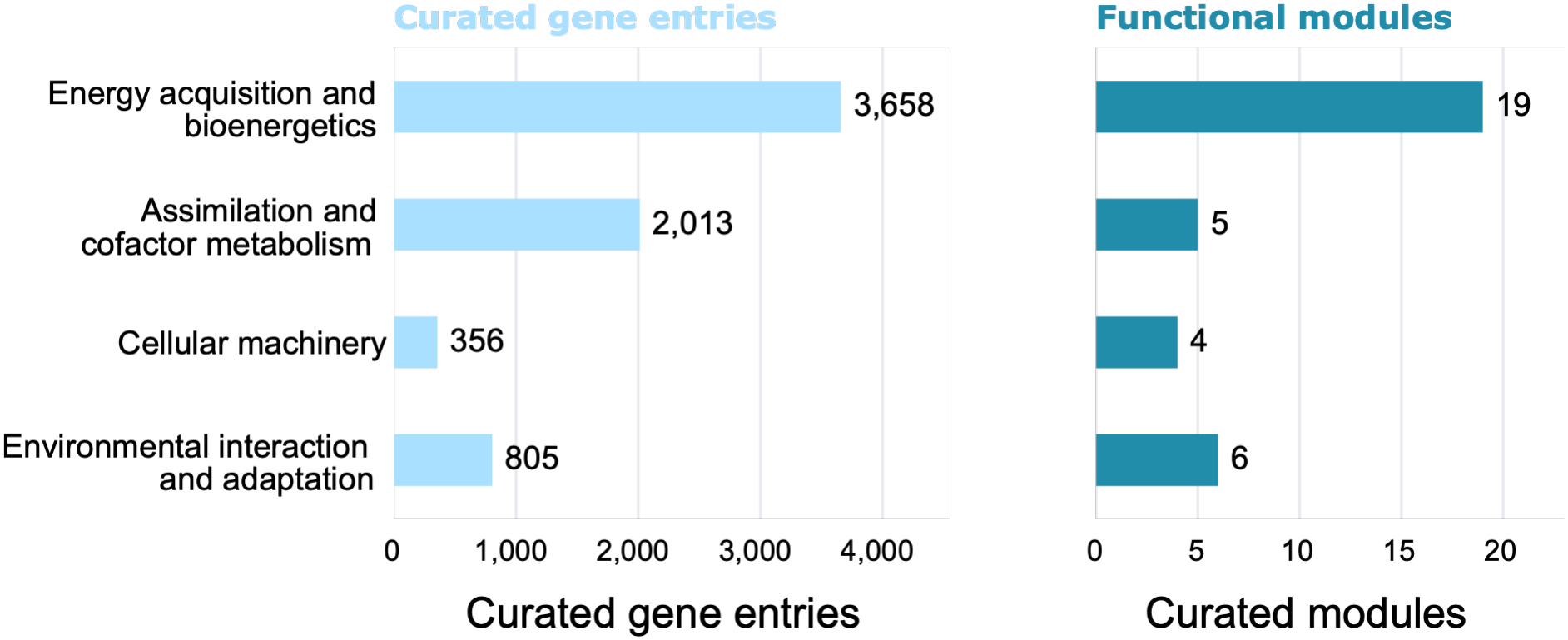
Expanded functional curation and organization in DRAM2 SUMMARIZE. Horizontal bars show the number of curated gene entries (left) and functional modules (right) across four DRAM2 ‘Topics’. Together, these comprise 6,832 curated gene entries organized into 34 functional modules across 18 Excel sheets. The fifth ‘Topic’, Genome Quality Control, is detailed in **Supplementary Note 3**. In comparison, DRAM1 Distill (v1.4.4) contained 3,814 curated gene entries across eight Excel sheets, with approximately 29 functional headers that varied in structure and coverage. DRAM2 standardizes this functional organization.

## Supplementary Notes

### Supplementary Note 1-DRAM2 Performance Benchmarking

DRAM2 annotation runtime is influenced by two user-defined parameters: the number of genes queried and the number and composition of databases searched. To evaluate computational performance across these dimensions, we benchmarked DRAM2 using four datasets containing 1 (Dataset 1), 15 (Dataset 2), 208 (Dataset 3), and 2,506 (Dataset 4) microbial genomes (4,249, 53,980, 855,762, and 6,757,367 genes, respectively). We evaluated six database configurations of increasing scope. DB1 used KOfam alone. DB2 (DRAM lite) combined KOfam with the DRAM HMM database, and DB3 added dbCAN3 for carbohydrate-active enzyme annotation. DB4 included the five databases required for the biogeochemistry summary (KOfam, the DRAM HMM database, dbCAN3, MEROPS, and the metals database). DB5 included all databases required to generate the five ecosystem summaries, and DB6 included all databases supported by DRAM2. Both DB5 and DB6 excluded antiSMASH.

Benchmark jobs were submitted using the Slurm workload manager on a high-performance computing (HPC) cluster at Colorado State University. The hardware configuration comprised an x86_64 CPU architecture, two sockets, 24 physical cores per socket, two threads per core (96 logical CPUs total), and approximately 1.5 TB of RAM. DRAM2 (version beta43) and Nextflow (version 25.04.7, build 5955) were used for all DRAM2 CPU benchmarks with the Singularity execution profile. DRAM1 benchmarks were conducted using DRAM version 1.5.0. DRAM2 workflows used the --call, --annotate, and --rename options, with database-specific YAML parameter files and shared database and cluster configuration files.

Initial Slurm jobs for DRAM1 and DRAM2 requested equivalent computational resources (two CPUs, 8 GB of memory, and a 28-day time limit). However, whereas DRAM1 executes within a single Slurm job, DRAM2 uses Nextflow to distribute computational tasks across additional Slurm jobs with independently allocated resources. Thus, equivalent initial job allocations do not imply equivalent total computational resource utilization. The benchmark cluster configuration retained DRAM2’s default maximum CPU, memory, and time limits, with several modifications to workflow-level settings. The Nextflow executor queue size was reduced from five to four, and time allowances for small and medium processes were extended from 4 to 24 hours and 8 to 84 hours, respectively. The time allowance for huge processes remained at the default of 168 hours.

Slurm array concurrency was limited to one task at a time (%1) for Dataset 1 (DB1–DB6), Dataset 2 (DB1–DB6), Dataset 3 (DB1–DB4), and Dataset 4 (DB3–DB5). All remaining configurations were submitted without an explicit array concurrency limit. These Slurm array limits controlled concurrency across separate dataset/database workflows, whereas the Nextflow executor queue size controlled task submission within each workflow. All other resource settings were retained at DRAM2 defaults. These benchmarks were conducted under a defined HPC configuration and were not optimized for maximum computational throughput in DRAM2. Additional performance gains in DRAM2 are achievable by tuning driver resources, executor settings, and task concurrency to the available computational infrastructure.

Elapsed wall-clock runtimes were obtained from Slurm accounting (**Fig. S3A**). Relative runtime across DRAM2 database configurations was calculated by dividing the elapsed runtime for each configuration by the DB1 runtime for the same dataset (**Fig. S3B**). For the direct comparison of DRAM1 and DRAM2, both versions were run with KOfam alone (DB1) on the same four input datasets. DRAM2 speedup was calculated as the DRAM1 runtime divided by the DRAM2 runtime for matched KOfam-only runs (**Fig. 1B**). To account for differences in workflow architecture, memory use was compared using the maximum per-job peak resident set size (RSS, GiB). For DRAM1, peak RSS was obtained from Slurm’s .batch step; for DRAM2, the highest peak RSS recorded across individual Nextflow tasks was reported (**Fig. S3C**). This metric captures the largest observed memory demand of an individual computational job rather than aggregate memory consumption across concurrently executing jobs. All runtime and memory comparisons were based on completed runs.

### Supplementary Note 2-HMM Development Methods

We developed 45 de novo Hidden Markov Models (HMMs) for functions that are often difficult to distinguish using KEGG or other database annotations alone. DRAM2 uses HMMs to resolve key processes, including distinguishing methanotrophy from ammonia oxidation, different routes of nitrate reduction, different classes of hydrogenases, and other functionally related proteins. While other platforms have evaluated HMM performance against KO assignments [1], our approach minimizes reliance on potentially misannotated database entries by prioritizing reference protein sequences with experimentally supported or curated functions.

For each HMM, we first compiled seed sequences, defined as reference sequences with experimentally supported or curated function, and decoy sequences, defined as closely related genes with a distinct function from the target (e.g., AmoA as decoys for PmoA). Sources of all seed and decoy sequences are listed in the table HMM_Table_DRAM2.xlsx deposited on Zenodo. To capture sequence diversity beyond these references, seed and decoy sequences were queried against GTDB 220 [2] using MMseqs2 easy-search (v. 4e23d5f1d13a435c7b6c9406137ed68ce297e0fc) [3].

The resulting hits were considered homologous sequences to the verified seed and decoy sequences. Combined sequence sets were aligned with MAFFT (v.7.055b; --auto) [4], trimmed with trimAl (v.1.4.rev22; -gappyout) [5], and used to infer maximum-likelihood trees in IQ-TREE (v.1.6.8) [6] with ModelFinder Plus model selection (-m MFP) [7], 1,000 bootstrap replicates. Trees were rooted on decoy clades, and target protein clades were identified based on the phylogenetic placement of seed sequences relative to decoys. Seed homologs within target clades were used to construct each HMM, while reference seed sequences were excluded from model construction and retained for performance evaluation and score threshold calibration.

Multiple HMMs were built for cases where multiple monophyletic clades formed for a function. Targets whose seed sequences did not form a clade distinct from the decoys were discarded from building the HMM profile. HMM input sequences were realigned with MAFFT and trimmed with trimAl, and profiles were built with HMMER hmmbuild (v.3.4) [8].

The resulting HMMs were evaluated against reference seed and decoy sequences using hmmsearch (v.3.4). Model-specific score thresholds were established such that >80% of seed sequences and <10% of decoy sequences passed. HMM performance was subsequently evaluated using independent validation datasets. For each HMM, we report the number of seed and decoy sequences used for development, supporting literature, target protein clade(s), phylogenetic breadth of the positive controls, reference sequences, and final HMM score and/or model-coverage thresholds used to classify sequences as positive. These data are provided in **Supplementary Data 1** and deposited on Zenodo (10.5281/zenodo.24377438), together with the corresponding phylogenetic trees and HMM profiles. Specific methods for a subset of HMMs built are provided below.

#### Hydrogenase HMMs

Hydrogenase HMMs were built at the group level defined by Greening et al. (2016) (e.g., [NiFe] group 1, [FeFe] group A) rather than the subgroup level (e.g., [NiFe] group 1a), because many subgroups did not form distinct clades in trees and thus subgroups could not be distinguished by phylogeny alone. Seed sequences were taken from the reference hydrogenase sequences of Greening et al. (2016) [9], supplemented with archaeal [FeFe] groups E and F [10] and O2-tolerant [NiFe] hydrogenases [11]. To best capture the expansive diversity of hydrogenases represented across microorganisms, homolog retrieval was modified so that homologs represented the breadth of each group. For each seed and decoy query, a specified number of top GTDB 220 hits above a minimum bit score was retained using a custom script. Group-specific sequence retrieval parameters are provided in **Supplementary Data 1**.

#### McrA HMM

For the McrA HMM, we had a previously established methanogen database to use as a source of seed sequences. Our database includes environmental MAGs from numerous ecosystems, as well as publicly available genomes for established methanogen isolates. For all, we used DRAM v.1.4.4 to annotate genomes and identify putative McrA sequences which we used as seed sequences in HMM building. Biochemically validated decoy sequences (e.g AcrA) were retrieved from relevant literature. CD-HIT (v.4.6) [12] was used to cluster amino acid sequences at 100% sequence identity (to ensure a database of unique sequences), and then the output set of sequences was used to construct HMMs as described above. For HMM validation, a new set of methanogen McrA sequences were retrieved from NCBI and in-house experimental data.

#### AmoA/PmoA/PxmoA/XmoA HMMs

For the copper-containing membrane monooxygenase (CuMMO) family, 65 curated reference protein sequences were evaluated, of which 61 were retained across 14 HMM groups. These included ammonia monooxygenase (AmoA), particulate methane monooxygenase (PmoA), and other related CuMMO proteins associated with methane, ammonia, or short-chain hydrocarbon oxidation. Reference sequences were supplemented with homologs identified from GTDB 220 (1,176 sequences), and phylogenetic relationships were used to distinguish target clades from closely related non-target sequences. Because protein annotations alone were insufficient to reliably distinguish some CuMMO functions, HMMs were constructed for individual phylogenetic groups, including separate bacterial, archaeal, and other divergent monooxygenase lineages. Model-specific bit-score thresholds were evaluated against curated reference sequences and related CuMMO homologs to assess sensitivity and specificity and identify potential cross-reactivity between closely related groups.

### Supplementary Note 3-Quality Control Topic

The fifth ‘Topic’ (not shown in **Fig. S4**) promotes standardized reporting of genome quality across microbiome studies. DRAM2 reports genome size, contig number, N50, gene counts, and rRNA and tRNA gene representation, alongside completeness and contamination estimates from CheckM2 [13] and taxonomic assignments from GTDB-Tk [2], when provided by the user. DRAM2 applies the Minimum Information about a Metagenome-Assembled Genome (MIMAG) criteria established by the Genomic Standards Consortium [14], providing users with consistent genome quality classifications and information to facilitate genome deposition, publication, and comparisons across studies.

### Supplementary Note 4-Genome-Resolved Traits

DRAM2 infers metabolic traits for each genome or MAG by evaluating curated rules against its gene annotations. ‘Traits’ profiles metabolisms spanning energy acquisition (phototrophy and chemotrophy), electron donor utilization (e.g., ammonia, methane, sulfur, and iron), terminal electron acceptor utilization (e.g., oxygen, nitrate, sulfate, and iron), and carbon acquisition and transformation strategies (e.g., CO_2_ fixation, fermentation, and substrate-specific methanogenesis). Additional traits capture nitrogen fixation and broader metabolic capabilities for which reaction directionality is difficult to infer from genomic information alone (e.g., hydrogen metabolism and acetogenesis versus acetate oxidation). Together, these traits provide a standardized framework for inferring microbial energetic lifestyles across diverse genomic collections (**Fig. 1A, D, Supplementary Data 1**).

The Traits Rules tab in **Supplementary Data 1** lists the 28 reportable traits and their rules. References prefixed with **@** point to definitions in the Common Rules tab, where they resolve to annotation identifiers, custom protein HMM hits, or additional rules. The & **operator** requires all linked conditions to be met, the | **operator** allows alternative conditions, **not()** requires that a condition is unmet, and **at_least()** specifies how many members of a defined set must be detected. This structure allows each trait to specify which evidence is required and which markers or pathways can substitute for one another. The evidence required varies by trait and is versioned in the Read the Docs that accompanies DRAM2 software.

#### Trait inference and confidence

Trait rulesets integrate diagnostic genes, supporting pathway genes, and alternative enzyme systems. Many trait assignments leverage HMMs included in DRAM2 (**Supplementary Data 1**), enabling discrimination between functionally distinct but closely related proteins. Taxonomic information, when provided as a tabular input (e.g., GTDB taxonomy strings), further refines metabolic inferences, particularly when distinguishing methanogenesis from anaerobic methane oxidation and resolving hydrogenotrophic, acetoclastic, and methylotrophic methanogenesis.

A positive trait call indicates that the available evidence satisfies the rule and supports an inference of metabolic potential. Missing annotations or incomplete genome recovery can leave a rule unsatisfied even when the organism has the trait. As such we recommend at least 70% complete and less than 10% contamination. This limitation also affects exclusion rules. For example, failure to detect respiratory markers in an incomplete MAG can contribute to an *obligate fermenter* call, so that label should be interpreted as a genomic prediction of fermentative metabolism.

DRAM2 reports two tiers of trait confidence. Higher-confidence assignments (confidence 1), derived from curated DRAM2 rulesets, are listed first in the tabular output. The second tier (confidence 2) comprises four less specific metabolic attributes, often times from a single gene, several of which overlap with higher-confidence traits but rely on annotations with lesser functional resolution (e.g., shared KEGG assignments for ammonia and particulate methane monooxygenases) or lack the taxonomic information required to distinguish metabolic strategies (e.g., methanogenesis versus anaerobic methane oxidation). These lower-confidence assignments remain informative for metabolic screening but are reported separately as potential metabolic capabilities at the end of the trait output to minimize overinterpretation and erroneous metabolic classification.

#### Trait validation

Validation against physiologically characterized microorganisms demonstrated high recall across diverse metabolic capabilities, particularly nitrogen cycling, methane metabolism, and sulfate reduction (**Fig. 1D**). Individual pathways contributing to an aggregated trait can differ in annotation performance. For example, the CO_2_ fixation trait encompasses seven distinct pathways^14^. The overall recall for the CO_2_ fixation trait was 84%, with three of these pathways exceeding 90% recall, while others exhibited lower recall. For every trait in DRAM2, the pathway-specific performance and underlying trait rulesets are provided in **Supplementary Data 1**.

#### Optimizing trait inference through specialized database selection

Given the computational burden of comprehensively annotating increasingly large genomic collections, DRAM2 supports a reduced database configuration (Database2) that supports ‘Traits’, using only KOfam and DRAMhmm as databases (**Fig. S3**). This configuration reduces runtimes threefold relative to annotation with all benchmarked databases (**Supplementary Table 1, Tab 1**). This prioritized database configuration enables rapid, standardized metabolic trait profiling of thousands of genomes, allowing users to screen for metabolic capabilities of interest and prioritize genomes for more comprehensive annotation.

